# Deep coherent breathing selectively reorganizes cardiorespiratory dynamics during practice and reveals shared recovery with paced-breathing control

**DOI:** 10.64898/2026.11.30.770211

**Authors:** Abhay Koushik, Maria Azanova, Vadim V. Nikulin, Arno Villringer

## Abstract

Slow breathing is widely used to regulate stress and arousal, yet the research on its effects on heart-rate and heart-rate variability (HRV) remains limited by three ambiguities: passive controls obscure respiratory-frequency specificity, HRV during breathing is often conflated with post-practice recovery, and HRV metrics are interpreted without separating spectral, time-domain, and respiration-linked mechanisms. We addressed these limitations in a preregistered within-participant active-control study comparing deep coherent breathing (DB) at 6 breaths/min with control breathing paced at each participant’s resting respiratory rate. Continuous electrocardiography and respiration were recorded during pre-intervention rest, active breathing, immediate post-intervention rest, and late recovery (10-mins); Depression Anxiety Stress Scales were assessed before and after each session. Bayesian multilevel models quantified baseline-adjusted condition differences, within-condition change, intervention-period frequency effects, breathing-rate-adjusted effects, and practical equivalence. Consistent with previous studies, DB increased total cardiac variability (SDNN) and low-frequency to high-frequency (LF/HF) HRV, decreased respiration-cardiac phase locking during immediate recovery, and reduced perceived post-session stress. Control breathing also increased SDNN, showing that greater total variability was not unique to slow respiratory frequency. The key novel result was temporal and comparator-specific: after the breathing task, baseline-adjusted HRV and DASS outcomes showed no robust deep-vs-control differences, with several measures supporting practical equivalence; during active breathing, however, deep coherent breathing produced substantially stronger spectral, time-domain, and respiration-linked HRV responses than control. Breathing-rate-adjusted models confirmed that slow-specific effects were clearest during the intervention rather than recovery. Deep coherent breathing therefore acts primarily as an on-practice cardiorespiratory regulator, whereas immediate recovery partly reflects processes shared across paced-breathing conditions. Therapeutically, deep coherent breathing may be especially useful for acute cardiorespiratory regulation, whereas sustained attention to a regular breathing rhythm may itself contribute to post-practice recovery.

**Impact Statement:** It remains unclear whether effects attributed to deep coherent breathing reflect its slow respiratory frequency or processes shared with paced breathing more generally. Using a preregistered within-participant active-control design, we separated cardiorespiratory effects during practice from physiological and affective responses afterward. Frequency-specific differences were clearest during active breathing, whereas baseline-adjusted post-practice physiology and post-session affect were largely comparable across conditions. These findings distinguish slow-frequency cardiorespiratory regulation from responses shared across paced-breathing practices.

## Introduction

Voluntary control of breathing provides a direct route through which humans can influence bodily state. Slow-breathing practices also have a long history within Yogic traditions, where Prāṇāyāma refers to the deliberate regulation of breath rather than breathing just as a background process without control or awareness. These are used across clinical, contemplative, and performance settings to regulate arousal and emotion, and are commonly assumed to act through autonomic pathways. Deep coherent breathing, subsequently termed deep breathing (DB) or slow coherent breathing as it is paced near six breathing-cycles-per-minute (6 bcpm; 0.1 Hz), has received particular attention because it approximates the resonance frequency of the cardiovascular system, can amplify respiratory-sinus arrhythmia, increase heart rate variability (HRV), engage baroreflex mechanisms, improve interoceptive awareness, and reduce subjective stress (Lehrer et al., 2003; Bilo et al., 2012; Zaccaro et al., 2018; Leganes-Fonteneau et al., 2021; Shao et al., 2024). Yet the physiological specificity of deep breathing remains unresolved. In particular, it is unclear which effects arise from slow respiratory frequency itself and which reflect broader features shared by paced breathing practices, including attentional engagement, respiratory regularity, motor restraint, expectancy, and quiet physiological regulation.

This distinction matters for both theory and intervention design. Many breathing studies compare deep breathing with rest, spontaneous breathing, or passive control conditions rather than with an active paced-breathing control, limiting the ability to isolate respiratory-frequency-specific effects from broader effects of paced breathing, relaxation, attention, and quiet sitting (Lehrer et al., 2003; Bilo et al., 2012; Zaccaro et al., 2018; Shao et al., 2024). Such comparisons can show that breathing practice changes physiology, but they cannot determine whether the change is caused by the slow frequency itself or by components common to deliberate breath control more generally (Fincham et al., 2023). Paced breathing is itself an active regulatory task, combining respiratory timing, interoceptive attention, motor restraint, and expectancy-related processes that may independently influence autonomic and affective state. A stringent test of DB specificity therefore requires an active control condition in which breathing is also paced, but at a control frequency that preserves task structure while avoiding the canonical DB resonance range. This study addresses whether post-intervention changes commonly attributed to slow breathing instead reflect shared features of paced breathing, including respiratory regularity, attentional engagement, and active breath control.

A second challenge is that HRV is not a single physiological process. Common HRV indices quantify different aspects of heartbeat dynamics, including mean heart period, total variability, short-term variability, spectral redistribution, respiratory heart rate variability, and respiratory-cardiac phase coupling. These measures reflect interacting respiratory, baroreflex, sympathetic, and parasympathetic mechanisms, and physiological coupling itself can vary across states rather than changing along a single linear dimension (Lehrer et al., 2003; Bartsch et al., 2012; Valenza et al., 2018). This is especially important for Low-Frequency (LF) power and LF/HF ratio, which are frequently reported in breathing studies but cannot be reduced to simple indices of sympathetic activity or sympathovagal balance (Valenza et al., 2018; Shao et al., 2024). Recent recommendations further emphasize that respiration-linked cardiac variability should be treated as a specific respiratory-cardiac phenomenon rather than as a generic proxy for vagal tone (Menuet et al., 2025). Moreover, heart rate and breathing are not necessarily phase-aligned even during resonance-frequency breathing, indicating that respiratory-driven HRV amplitude and respiratory-cardiac phase coupling can dissociate (Lehrer et al., 2020). A mechanistic account of breathing therefore requires a multi-index approach that distinguishes rate, variability, spectral, and respiration-linked cardiac measures.

A third unresolved issue is temporal: breathing studies often treat intervention-period and post-intervention HRV as if they index the same physiological effect, but they may answer different mechanistic questions. HRV measured during paced breathing captures the direct consequences of imposing a respiratory rhythm on the cardiovascular system. In this window, respiratory timing can actively drive cardiac oscillations through respiratory sinus arrhythmia, venous return, vascular rhythms, vagal efferent activity, and baroreflex pathways. By contrast, post-intervention HRV addresses the time course over which this respiratory-driven organization dissipates after participants resume spontaneous breathing. Because these effects are expected eventually to return toward baseline, the key question is which physiological changes remain detectable during the first minutes after practice and how rapidly they attenuate thereafter. In the present design, the immediate post-intervention rest captured short-term carryover during the first 5 min, whereas the later assessment tested whether these effects remained evident after approximately 10 min of recovery. Thus, intervention-period HRV may index active respiratory driving, immediate post-intervention HRV may reflect residual cardiorespiratory modulation, and later HRV may reveal which effects persist after release from the imposed respiratory rhythm. An effect observed during deep breathing therefore does not necessarily imply a durable autonomic shift, while attenuation at later recovery does not negate a strong frequency-specific effect during the task. This temporal distinction is consistent with evidence that physiological coupling can change across states in a nonlinear manner (Bartsch et al., 2012), and with broader work showing that respiration can transiently organize brain and body dynamics during active breathing states (Kluger et al., 2023; Huang et al., 2026).

Here, we tested the physiological specificity of deep coherent breathing using a preregistered, within-participant active-control design. Participants completed DB at six breaths per minute and a matched active control breathing condition paced at their individually measured resting breathing rate, across two laboratory visits in randomized order. Electrocardiography and respiration were recorded during pre-intervention rest, paced breathing, immediate post-intervention rest, and later recovery, and self-reported depression, anxiety, and stress were assessed before and after each intervention using the Depression Anxiety Stress Scales (DASS-21; Lovibond & Lovibond, 1995). This design separated the recovery period from intervention-period physiology, allowing us to test whether deep coherent breathing produced stronger post-intervention effects than active control breathing, whether each condition produced within-condition autonomic and affective change, and which HRV measures were selectively modulated by breathing frequency during the intervention itself.

We analysed the data using Bayesian multilevel models that separated three inferential targets: baseline-adjusted post-intervention differences between breathing frequencies, within-condition pre-post change after each breathing condition, and frequency-specific HRV modulation during the breathing intervention itself. Evidence was quantified using Bayes factors, Bayesian false-discovery-rate correction, and regions of practical equivalence, allowing us to distinguish robust effects, inconclusive effects, and evidence for practical comparability. This framework allowed a stringent test of DB specificity.

Consistent with previous studies, we expected breathing near 0.1 Hz (i.e., 6 breathing cycles per minute) to amplify respiratory-linked cardiac oscillations, increase slow-frequency power and overall heart-period variability, and strengthen indices sensitive to RSA and baroreflex-mediated modulation (Lehrer et al., 2003; Joseph et al., 2005; Lin et al., 2014; Van Diest et al., 2014; Laborde et al., 2022; Sevoz-Couche & Laborde, 2022). What remained unresolved was whether these established effects were uniquely attributable to slow respiratory frequency when compared with an active paced-breathing condition, which HRV indices most clearly expressed this specificity, and how rapidly any effects vanished after active breathing ended. The active-control design therefore tested whether post-intervention autonomic and affective changes commonly attributed to DB might also arise from shared features of paced breathing, including attentional engagement, respiratory regularity, motor restraint, expectancy, and quiet physiological regulation. By separating active breathing physiology from immediate and later recovery, the study directly addresses when DB was physiologically specific, when its effects overlapped with paced breathing more generally, and which HRV measures best captured these distinct cardiorespiratory processes.

## Methods

### Ethics statement

The study was approved by the Ethics Commission of the Medical Faculty, University of Leipzig (133/24-ek). All participants provided written informed consent before participation. Participants received 13 euro per hour monetary remuneration on each day.

### Participants

Participants were healthy adults aged 18-35 years, recruited from the local community, institute database, and university mailing lists. Inclusion criteria included right-handedness, non-smoking status, no regular breathing-exercise or meditation practice, no excessive caffeine or alcohol consumption, and no coffee intake within two hours before the experiment. Exclusion criteria included current respiratory symptoms or infection, neurological, psychiatric, cardiovascular, or chronic medical conditions requiring medication, medication influencing psychological or cardiovascular function, recent illegal drug or cannabis use, pregnancy or breastfeeding, migraines, participation in a similar study, and inability or unwillingness to provide informed consent or receive information about incidental findings.

A total of 81 participants were recruited, of whom 79 completed both laboratory sessions. Our initial literature based power computation (See preregistration link at the end) showed a sample size of at least 60 participants would be enough to detect previously reported medium effects (van Breukelen, 2006; Jennings & Cribbie, 2016; Lakens, 2013, Shao et al., 2024, Chapman et al., 2024). For behavioral analyses, participants with missing or incomplete DASS data were excluded. For physiological analyses, participants were excluded if ECG signal quality was insufficient after manual inspection or if required inputs for point-process-based HRV correction (Citi et. al, 2012) and SAI/PAI estimation were unavailable. After manual quality-control exclusions, 71 (39 females, 32 males) participants were retained for cardiorespiratory analyses and 76 (40 females, 36 males) participants were retained for DASS analyses. Exclusions were due to incomplete condition coverage, poor ECG/respiration signal quality, or missing questionnaire data. The final HRV and DASS samples are reported separately because physiological and behavioral data availability differed after modality-specific quality control. See Supplementary Table 1 for detailed participant information.

### Study design

The study used a within-participant, counterbalanced, two-session design. Each participant completed both breathing conditions on separate days in pseudorandomized order: Deep coherent breathing and active control breathing. Each session lasted approximately 90 minutes. On arrival, participants were briefed about the session structure and informed that they would complete two different breathing conditions across the two study days. Height and weight were measured, and participants provided information about age, previous sleep duration, and how long ago their food and caffeine intake were.

The within-participant design and session structure are shown in Fig. 1a. Each session contained three main recording periods. First, participants completed two 5-minute open-eyes resting-state recordings with visual fixation, labelled rs1 and rs2. These recordings formed the 10-minute pre-intervention resting period. Second, participants completed two 5-minute breathing-intervention recordings, labelled test1 and test2. Before each intervention block, participants completed a 90-second training period using a visual breathing cue. During the 5-minute intervention recordings, the visual cue was removed and participants continued the trained breathing pattern while fixating on a cross. Third, participants completed two 5-minute open-eyes post-intervention resting-state recordings, labelled rs3 and rs4. A self-paced break of up to one minute was offered after each 5-minute block.

**Figure 1.**
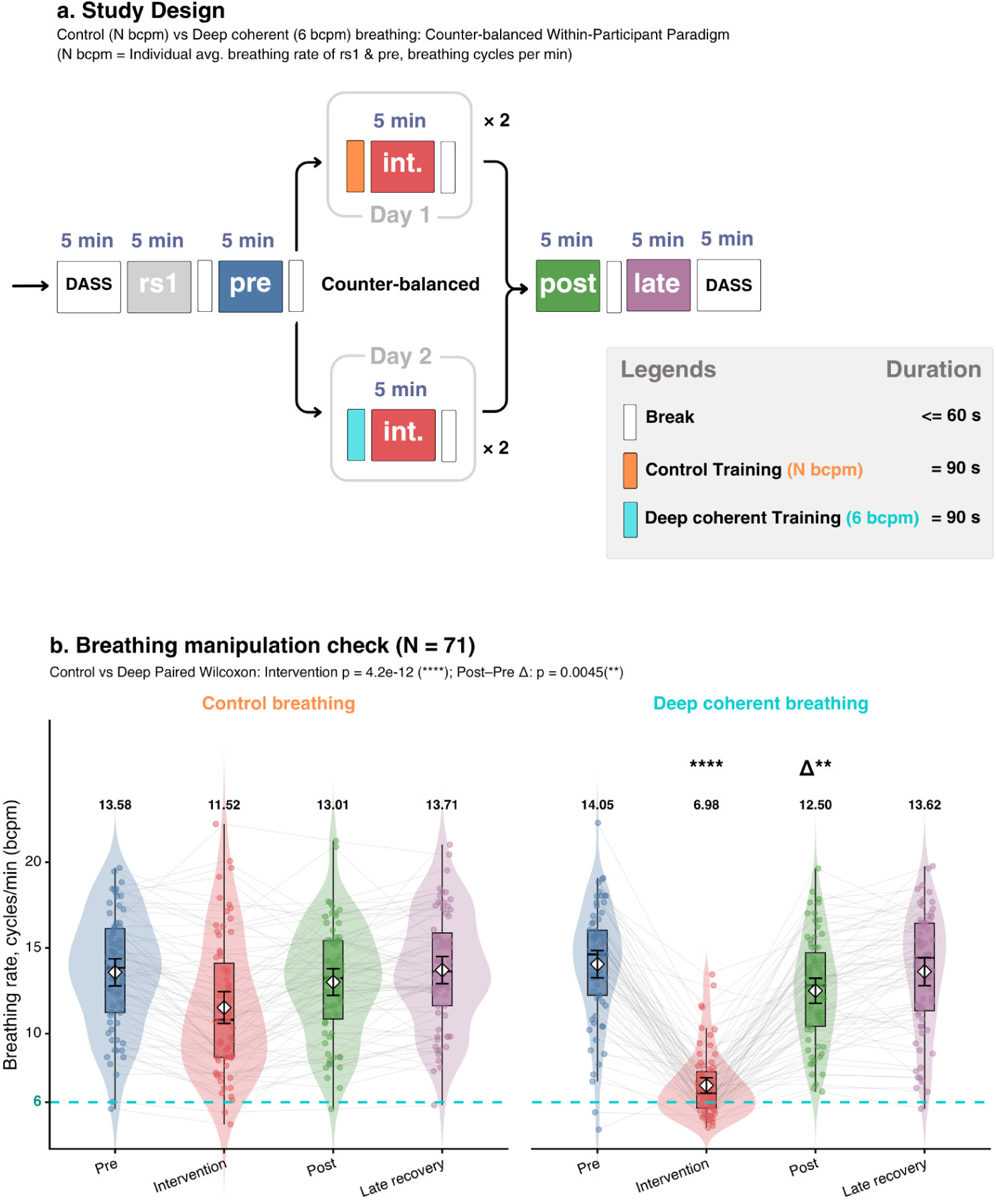
Study design and breathing manipulation check. **(a)** Study design. Participants completed a counterbalanced, within-participant breathing paradigm comparing control breathing at each participant’s natural breathing rate (N bcpm) with deep coherent breathing (DB) at 6 breathing cycles per minute (bcpm). The two conditions were administered on separate experimental days, each comprising two 5-min intervention blocks preceded by baseline recordings and followed by post-intervention and late-recovery recordings. DASS-21 assessments were administered before and after the physiological recording sequence. **(b)** Breathing manipulation check (N = 71). Violin plots show breathing rates during the pre-intervention, intervention, post-intervention, and late-recovery phases for both breathing conditions. During the intervention, breathing rate was lower in the DB condition than in the control condition (paired Wilcoxon signed-rank test, p = 4.2 × 10⁻¹²), approaching the prescribed target of 6 bcpm (dashed horizontal line). Pre-to-post changes in breathing rate also differed between conditions (p = .0045). Numerical labels and white diamonds indicate arithmetic means; boxplots indicate medians and interquartile ranges, and grey connecting lines denote paired participant observations. **Abbreviations:** DASS-21, Depression Anxiety Stress Scales-21; DB, deep coherent breathing; bcpm, breathing cycles per minute; N bcpm, participant-specific natural breathing rate; pre, pre-intervention; post, post-intervention.

In the DB condition, participants were paced at 6 bcpm and instructed to breathe comfortably in synchrony with the cue. No explicit depth instruction was given. In the control-breathing condition, participants were paced at their individually measured baseline breathing rate, defined from the pre-intervention resting-state respiration recordings, and were instructed not to breathe deeply. This was to avoid people from passing out or hyperventilating from breathing deep in the control group as the breathing rate is already high compared to DB. This active control condition was intended to match the attentional and paced-breathing components of the DB condition while avoiding the 6 bcpm frequency and deliberate deep breathing. The ratio of inhale to exhale is 2:3 in both conditions. This also enabled us to strictly control for the effects shared with active breath-control.

The DASS-21 questionnaire was administered before and after each experimental session. Participants also self-rated on a scale [1-10] their sleepiness before breaks and breathing difficulty after each intervention block.

### Physiological recording

Continuous physiological recordings were acquired using a BrainProducts system at 2500 Hz. ECG was recorded using a Lead II configuration, with the positive electrode placed at the lower left rib region, ground at the left arm, and reference at the right arm. Respiration was recorded using two pressure belts placed around the chest and abdomen. EEG was also recorded using a 64-channel actiCAP system with ground at Fpz and reference at FCz, and EOG was recorded using an electrode placed below the right eye. The present analyses were restricted to ECG, respiration, and DASS outcomes.

### Computation of cardiac and respiratory indices

Indices were computed from predefined 5-minute windows: rs1, rs2, test1, test2, rs3, and rs4, consistent with standard short-term HRV analysis conventions (Kuo, C. D., & Chen, G. Y. (1998); Berntson et al., 1997; Shaffer & Ginsberg, 2017; Laborde et al., 2017). The primary pre-intervention resting-state window was rs2, hereafter referred to as rs-pre. The primary post-intervention resting-state window was rs3, hereafter referred to as rs-post. The final resting-state window, rs4, was retained for exploratory analyses of post-intervention dynamics. Intervention-phase indices were computed from test1 and test2 and were averaged when testing intervention-period effects.

The primary cardiac indices included mean heart rate, RMSSD, coefficient of variation of RMSSD (cvRMSSD), SDNN, LF power, HF power, and LF/HF ratio. RMSSD was defined as the root mean square of successive interbeat-interval differences. cvRMSSD was computed as RMSSD divided by mean interbeat interval, providing a heart-period-normalized variability index to reduce dependence on mean heart rate or mean interbeat interval (Sacha, 2013, 2014). SDNN was defined as the standard deviation of normal-to-normal intervals. For frequency-domain HRV, the irregularly sampled inter-beat interval series was interpolated onto a uniform 4-Hz grid using cubic interpolation, with linear interpolation used if cubic interpolation failed. The interpolated series was mean-centred, and power spectral density was estimated using Welch’s method (Welch, 1967) with segments of up to 256 samples, corresponding to 64-s windows at 4 Hz, 50% overlap, a Hann window, and mean averaging of the resulting periodograms. For segments shorter than 256 samples, the full available series was used. LF and HF power were obtained by trapezoidal integration of the power spectral density over 0.04 - 0.15 Hz and 0.15 - 0.40 Hz, respectively, and LF/HF was calculated as the ratio of LF to HF power.

Additional autonomic indices included SAI, PAI, and SAI/PAI ratio, computed beat-by-beat using the approach of Valenza et al. (2018). Respiration-linked HRV was quantified using three complementary measures because respiratory frequency and respiratory depth can influence HRV estimates, especially RSA and HF-HRV, and because conventional HF power captures respiration-linked vagal modulation most directly when breathing falls within the conventional HF range of 0.15 - 0.40 Hz (Brown et al., 1993; Grossman & Taylor, 2007; Denver et al., 2007; Lewis et al., 2012; Quintana et al., 2016; Laborde et al., 2017).

First, peak-valley RSA was computed by identifying respiratory cycles and calculating the difference between the maximum interbeat interval during expiration and the minimum interbeat interval during inspiration, following established breath-by-breath RSA quantification approaches (Grossman et al., 1990; Denver et al., 2007; Lewis et al., 2012). Second, breathing-frequency-centered HF power was computed by estimating IBI spectral power around the participant’s actual breathing frequency, using a narrow bandwidth around the respiratory frequency. This was intended to capture respiration-locked cardiac variability when paced breathing occurred below the conventional HF range (Brown et al., 1993; Bailón et al., 2007; Quintana et al., 2016; Laborde et al., 2017; Sévoz-Couche & Laborde, 2022). Third, phase-based respiration-cardiac coupling was quantified by band-pass filtering the IBI signal around the participant’s breathing frequency, extracting instantaneous phases of respiration and IBI using the Hilbert transform, and computing phase-locking value between the two phase-time series. This approach follows established phase-synchrony methods and prior applications to cardiorespiratory coupling and cardiorespiratory phase synchronization (Lachaux et al., 1999; Mrowka et al., 2000; Bartsch et al., 2012; Lucchini et al., 2018).

### Preprocessing and data exclusion

ECG data were inspected for signal quality and R-peak detection accuracy in Python using NeuroKit2. R-peaks were initially identified using NeuroKit2’s default detection procedure, followed by custom rule-based filters designed to identify and correct implausible or extraneous peak detections (see Code Availability Statement). Recordings for which automated detection or correction remained inadequate were visually inspected and manually corrected; this was required for six recordings. Overall, most completed recordings yielded ECG signals of sufficient quality for automated or manually verified R-peak extraction; Participants were excluded from physiological analyses if ECG recording failed or if signal quality was insufficient in pre- or post-intervention resting-state recordings. Respiratory-belt data were inspected for signal dropout or failure. If one belt failed but the other retained clearly detectable respiratory cycles, the usable belt was retained. If both belts failed, the participant was excluded from analyses requiring respiration. Participants were also excluded if they had incomplete condition coverage or missing data necessary for the planned physiological computations. After all physiological quality-control and completeness criteria were applied, 71 of 79 completers were retained for cardiorespiratory analyses.

Outlier screening was applied at the participant level to avoid selectively excluding individual sessions or specific HRV metrics. For each participant, mean resting heart rate and mean resting breathing rate were computed across available pre- and post-intervention recordings from both conditions. There were no participants with extreme physiological profiles exceeding three standard deviations on either variable, so none were excluded from the relevant analyses. Continuous variables were standardized across participants before modelling. For HRV change-score models, however, outcomes were scaled by the baseline standard deviation without mean-centering, so that the intercept retained its interpretation as the average change from baseline while remaining on a standardized scale.

### Statistical analysis

All confirmatory analyses were performed using Bayesian linear mixed-effects models fitted in R using brms. Distributional properties of model outcomes were evaluated, and models were fitted using either Gaussian or Student-t likelihoods depending on the empirical distribution of each outcome. Student-t likelihoods were used when robust estimation was preferred for heavy-tailed or skewed outcomes. Separate models were fitted for each physiological or self-report outcome. Participant was included as a random intercept in all primary models. The condition was coded with control breathing as the reference condition, such that the coefficient for DB estimated the adjusted deep-minus-control difference.

First, the change-score models for DB and control separately were fitted as:

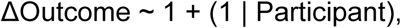

where ΔOutcome was computed as rs-post minus rs-pre for both HRV and DASS measures. And for sustained results: ΔOutcome was computed as rs4 - rs-pre.

To test DB vs control paradigm on the cardiorespiratory physiology (HRV), post-intervention HRV or respiration-linked HRV was modelled as a function of pre-intervention value and condition:

1. HRV(rs-post) ∼ HRV(rs-pre) + Condition + (1 | Participant).

Similarly for behavioral and affective states, post-intervention DASS scores were modelled as a function of pre-intervention DASS score and condition:

2. DASS(post) ∼ DASS(pre) + Condition + (1 | Participant).

Finally, to assess the frequency-specific mechanistic influences during the intervention itself:

3. HRV(intervention) ∼ HRV(rs-pre) + Condition + (1 | Participant),

We performed additional control analysis to address individual differences and sensitivity analyses of these Bayesian models whose details can be found in the Supplementary Analysis 1-6.

### Priors, ROPE, Bayes factors, and Bayesian FDR

All continuous outcomes and predictors were analysed on a standardized scale unless otherwise specified. For the primary adjusted post-intervention models, we used weakly regularizing normal priors on population-level regression coefficients. The autoregressive pre-intervention coefficient was assigned a positive regularizing prior, reflecting the expectation that post-intervention values would be correlated with pre-intervention values. For HRV outcomes, the pre-intervention coefficient was assigned a Normal(0.5, 0.5) prior. Condition and interaction effects were assigned zero-centred priors on the standardized effect scale, with Normal(0, 0.20) as the primary prior. For DASS outcomes, standardized regression coefficients were assigned broader Normal(0, 0.5) priors because questionnaire scores differed in scale and distribution from the physiological HRV variables.

To assess prior sensitivity, all main models were additionally estimated under alternative prior specifications with narrower and wider prior scales for condition effects. These sensitivity analyses are reported in the Supplementary Analysis 6 and the complete table is attached as Supplementary Data.

Posterior summaries are reported as posterior modes with 95% highest density intervals. Posterior point estimates are reported as marginal posterior modes, calculated as maximum a posteriori (MAP) estimates using kernel density estimation. Evidence for directional effects was quantified using Bayes factors against the point null and is reported as BF. BF values greater than 3 were interpreted as evidence for the alternative hypothesis, values below 1/3 as evidence favouring the null, and values between 1/3 and 3 are inconclusive. Just for the completeness of reporting, we report those with BF greater than 2 which didn’t survive FDR as candidates but with inconclusive evidence. Practical equivalence was assessed using a region of practical equivalence (ROPE) of ±0.1 on the standardized outcome scale. To conclude absence of meaningful effects, we additionally quantified evidence for the effect being inside the ROPE and report this as BF_ROPE.

To account for multiple testing across outcomes, Bayesian false-discovery-rate correction was applied within each model family and coefficient set. For each tested coefficient, the local false-discovery probability was estimated from the posterior overlap with the ROPE, so that effects with greater posterior mass inside the ROPE contributed more strongly to the expected false-discovery rate. Effects were ranked by their posterior discovery evidence, and cumulative Bayesian FDR was computed across the ranked tests. Effects were treated as discoveries when the cumulative Bayesian FDR was below q = 0.05. Unless otherwise stated, positive findings reported in the Results survived this Bayesian FDR procedure.

Preregistered Bayesian design analyses indicated that the planned mixed-effects models were sufficiently sensitive to detect moderate condition effects, while also allowing evidence for practical equivalence when deep vs control effects were negligible.

### Use of Artificial Intelligence Tools

OpenAI ChatGPT and Codex (OpenAI, San Francisco, CA, USA) were used during analysis and manuscript preparation to assist with language editing, structural clarity, R-code debugging and refactoring, and consistency checks among statistical outputs, tables, figures, and reported results. These tools did not generate or alter the study data. All AI-assisted code and text were reviewed, tested, revised, and independently verified by the authors. The authors made all analytical and interpretive decisions, selected and verified all sources, and take full responsibility for the final manuscript.

## Results

### Manipulation check: breathing frequency adherence

Before the intervention, spontaneous breathing rates did not differ significantly between the deep coherent breathing (M = 14.10, SD = 3.37 bcpm) and control breathing sessions (M = 13.63, SD = 3.34 bcpm), paired *t*(70) = 1.93, *p* = .058, mean difference = 0.47 bcpm, 95% CI [−0.02, 0.96]. The breathing manipulation subsequently produced a successful separation between the two paced-breathing conditions. During the intervention, participants breathed substantially slower in the deep breathing condition (M = 6.98 bcpm, SD = 1.91) than in the control breathing condition (M = 11.52 bcpm, SD = 3.92),where the participants were trained to breathe at their individually estimated baseline breathing rate. Paired Wilcoxon test (V = 68, p<0.0001) confirms that the active control condition differed from DB in breathing frequency while preserving the paced-breathing task structure. The post intervention change (Δ: post-pre) in breathing rate was also larger during DB (MΔ = −1.55 bcpm, SD = 2.48) than control Breathing (MΔ = −0.57 bcpm, SD = 2.36), V = 782, p =.0045. This confirms that the active control condition differed from DB in breathing frequency while preserving the paced-breathing task structure (See Figure 1b).

### Deep coherent breathing produced immediate HRV and stress changes

We first tested whether deep coherent breathing produced measurable immediate post-intervention change from pre- to post-rest using condition-specific change-score models scaled by the baseline reference SD without mean centering (ΔOutcome Model: Deep).

In the deep-breathing condition, SDNN increased from pre- to post-rest (mode = 0.282, 95% CI [0.116, 0.401], BF = 155.35), respiration-cardiac PLV decreased (mode = -0.320, 95% CI [-0.551, -0.140], BF = 67.36), and LF/HF ratio increased (mode = 0.148, 95% CI [0.074, 0.228], BF = 124.35), with all three effects surviving Bayesian FDR correction. Stress scores also decreased after deep breathing (mode = -0.188, 95% CI [-0.287, -0.095], BF = 79.32), and this effect survived Bayesian FDR correction. Depression and anxiety scores did not show comparable evidence for change after deep breathing. Together, these results show that a single session of deep coherent breathing produced an immediate post-intervention shift in cardiac variability, respiration-cardiac phase organization, LF/HF structure, and perceived stress. See Fig. 2a.

**Figure 2.**
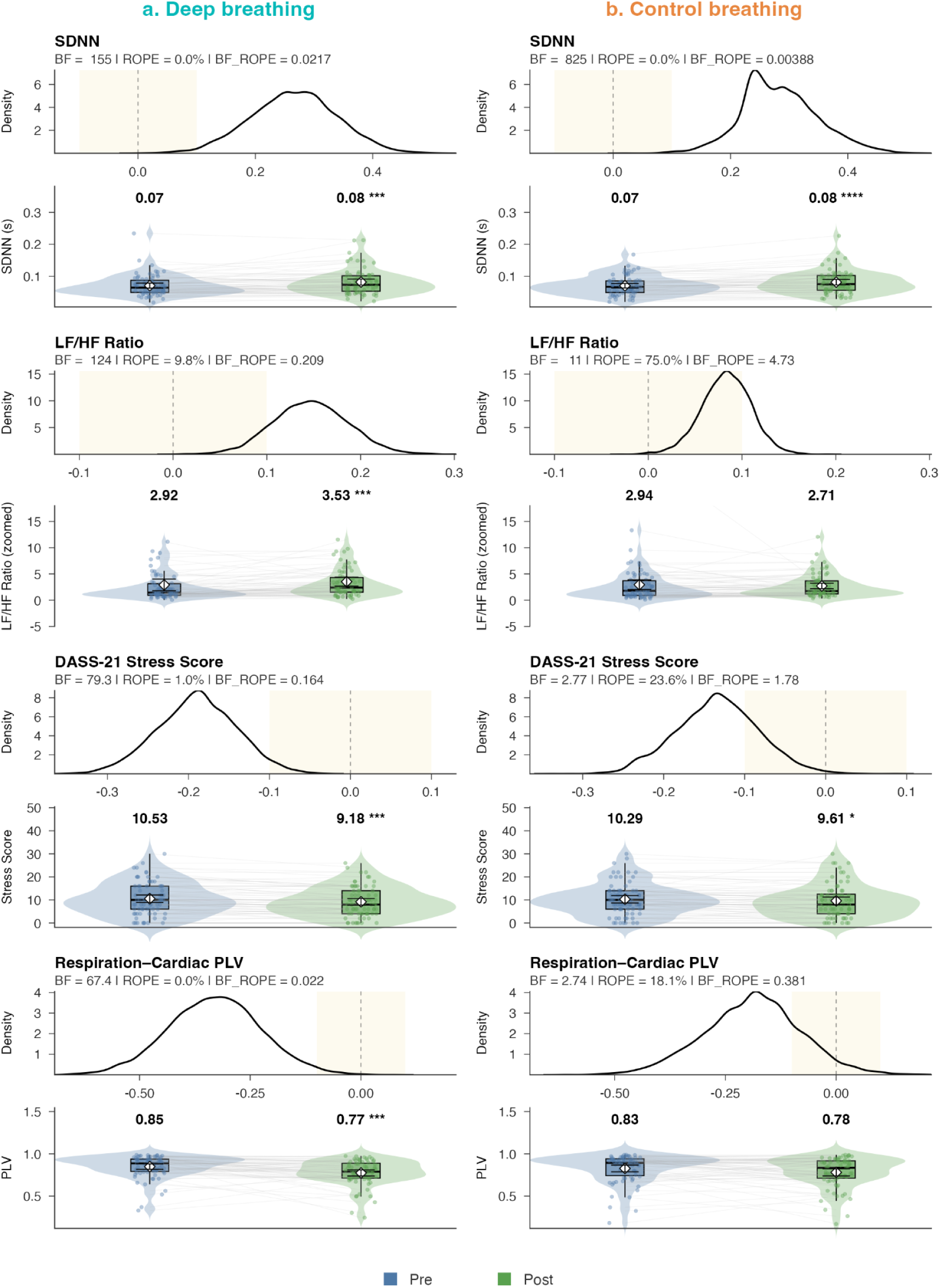
Within-condition pre-to-post changes in HRV and stress following deep coherent and active control breathing. **(a)** Deep coherent breathing and **(b)** active control breathing. All four displayed effects survived Bayesian FDR correction following deep breathing, whereas only SDNN survived correction following control breathing. For each outcome, the upper subpanel shows the posterior distribution of the estimated within-condition change, with the shaded region indicating the predefined ROPE (±0.10 standardized units) and the dashed vertical line indicating zero change. Effect estimates were scaled by the baseline reference SD without mean-centering. The lower subpanel shows paired observed values before (blue) and immediately after (green) the breathing intervention. Individual observations are connected by participant; boxplots indicate the median and interquartile range, white diamonds and numerical labels indicate arithmetic means, and error bars indicate 95% confidence intervals of the means. Asterisks denote unadjusted paired Wilcoxon signed-rank test results (one, two, three, and four asterisks indicate p < .05, .01, .001, and .0001, respectively). For visualization, extreme LF/HF values are outside the displayed range; all observations were retained in the analyses and distribution estimates. **Abbreviations:** HRV, heart rate variability; DASS-21, Depression Anxiety Stress Scales-21; SDNN, standard deviation of normal-to-normal intervals; LF/HF, low-frequency/high-frequency power ratio; PLV, phase-locking value; ROPE, region of practical equivalence; BF, Bayes factor against the point-null hypothesis; BF_ROPE, Bayes factor favouring an effect inside vs outside the ROPE; FDR, false discovery rate; SD, standard deviation.

In late recovery, SDNN remained increased relative to pre-rest after deep breathing (mode = 0.233, 95% CI [0.127, 0.424], BF = 76.53), and this effect survived Bayesian FDR correction. RSA peak-valley amplitude also showed a Bayesian FDR-retained late-recovery increase (mode = 0.178, 95% CI [0.048, 0.333], BF = 12.11), although its ROPE classification remained undecided.

### Active control breathing also produced measurable post-intervention changes

We next tested whether the active control condition was itself associated with pre-post intervention change using the condition-specific change-score model (ΔOutcome Model: Control). Control breathing was associated with a robust increase in SDNN from pre- to post-rest (mode = 0.237, 95% CI [0.158, 0.419], BF = 825.46), which survived Bayesian FDR correction. LF/HF ratio showed evidence for an increase (mode = 0.084, 95% CI [0.031, 0.134], BF = 11.00), stress scores decreased (mode = -0.134, 95% CI [-0.241, -0.044], BF = 2.77), and the estimated change in respiration-cardiac PLV also was negative (mode = -0.181, 95% CI [-0.413, 0.021], BF = 2.74), but none of these effects was retained after Bayesian FDR correction under the updated baseline-SD scaling. Mean heart rate also showed evidence for a decrease (mode = -0.108, 95% CI [-0.167, -0.044], BF = 34.51), but this effect remained ROPE-undecided and was not retained after correction. Depression and anxiety scores did not show reliable change and were better characterized as null or practically comparable across pre- and post-intervention assessments. These results indicate that paced control breathing was itself associated with measurable post-intervention physiological change, supporting its interpretation as an active physiological comparator rather than an inert control condition. See Fig. 2b.

### Sustained post-intervention profiles were largely comparable between conditions

We then tested whether the two breathing frequencies produced different sustained effects after accounting for pre-intervention levels. For HRV outcomes, post-rest values were modelled as a function of pre-rest values and breathing condition (Model 1). For DASS outcomes, post-intervention scores were modelled analogously as a function of pre-intervention scores and condition (Model 2). These models therefore tested whether the two conditions differed at post-intervention after accounting for individual pre-intervention levels.

Across HRV outcomes, no baseline-adjusted condition effect survived Bayesian FDR correction. The largest candidate effects were observed for LF/HF ratio and SAI, but both remained below the evidential threshold for a reliable condition difference. LF/HF ratio was higher after deep than control breathing, but the evidence remained inconclusive and the credible interval included zero (mode = 0.164, 95% CI [-0.012, 0.353], BF = 2.88). SAI showed a similarly inconclusive condition effect (mode = 0.113, 95% CI [0.007, 0.214], BF = 2.46). Other HRV outcomes showed weaker evidence for a sustained condition difference. See Figure 3.

**Figure 3.**
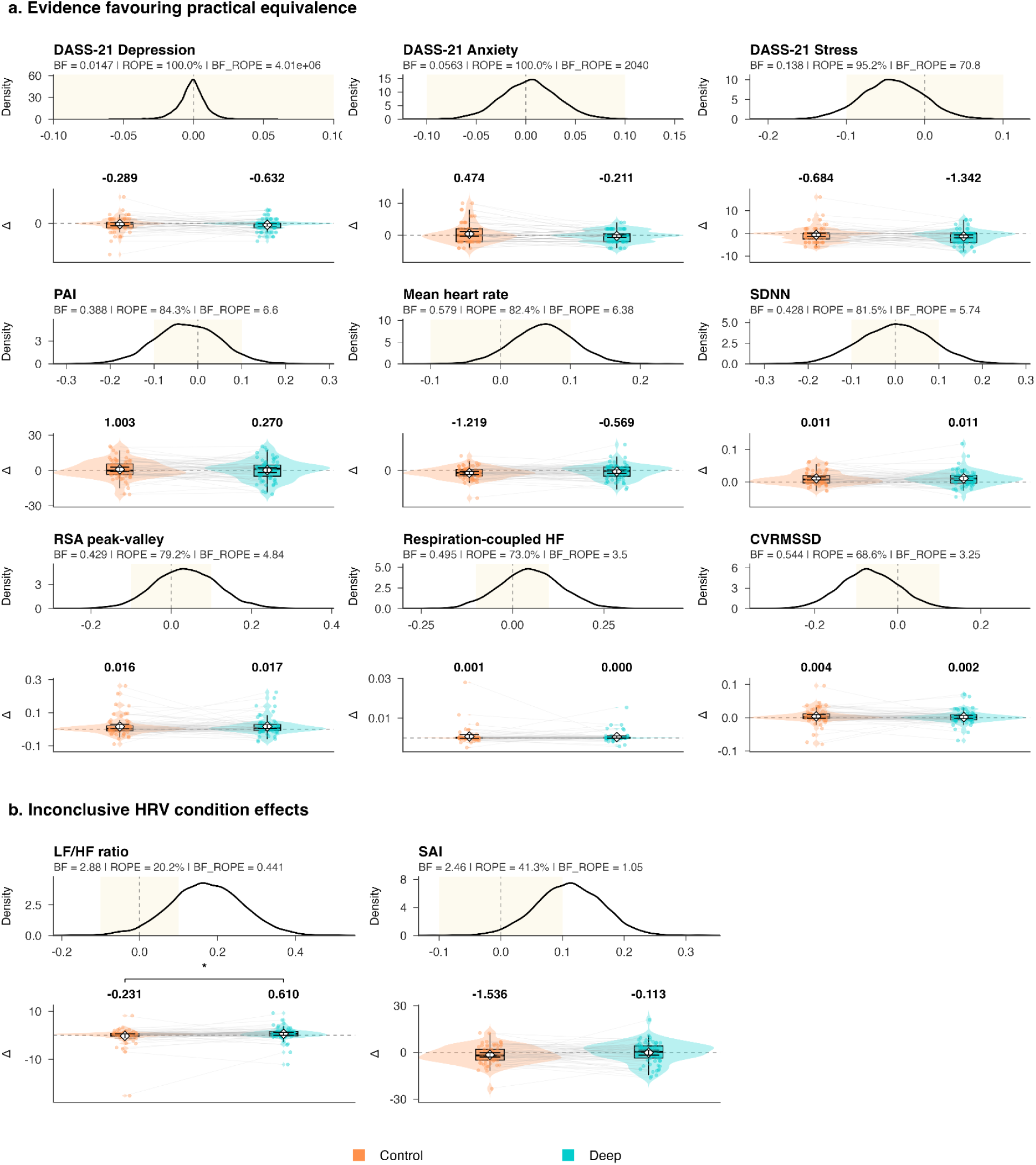
Baseline-adjusted post-intervention HRV and DASS-21 condition effects following deep coherent and active control breathing. **(a)** Outcomes showing evidence favouring practical equivalence (BF_ROPE > 3), including all three DASS-21 subscales and six HRV-derived measures. **(b)** LF/HF ratio and SAI, for which evidence for both a condition difference and practical equivalence remained inconclusive (BF < 3 and BF_ROPE < 3). None of the displayed condition effects survived Bayesian FDR correction. For each outcome, the upper subpanel shows the posterior distribution of the baseline-adjusted condition effect (deep minus control), with the shaded region indicating the predefined ROPE (±0.10 standardized units) and the dashed vertical line indicating zero effect. Values above each posterior distribution indicate BF, the posterior percentage inside the ROPE, and BF_ROPE. The lower subpanel shows paired observed pre-to-post change scores (Δ) for control (orange) and deep coherent breathing (cyan). Individual observations are connected by participant; boxplots indicate the median and interquartile range, white diamonds and numerical labels indicate arithmetic means, and error bars indicate 95% confidence intervals of the means. Asterisks denote unadjusted paired Wilcoxon signed-rank test results (one, two, three, and four asterisks indicate p < .05, .01, .001, and .0001, respectively). These descriptive change-score comparisons are distinct from the baseline-adjusted condition effects. **Abbreviations:** HRV, heart rate variability; DASS-21, Depression Anxiety Stress Scales-21; ROPE, region of practical equivalence; BF, Bayes factor against the point-null hypothesis; BF_ROPE, Bayes factor favouring an effect inside vs outside the ROPE; FDR, false discovery rate; LF/HF, low-frequency/high-frequency power ratio; SAI, sympathovagal activation index; PAI, parasympathetic activity index; SDNN, standard deviation of normal-to-normal intervals; CVRMSSD, corrected root mean square of successive differences; RSA, respiratory sinus arrhythmia; HF, high frequency; Δ, post-intervention minus pre-intervention value.

Several outcomes instead supported practical comparability between deep and control breathing. The practically equivalent HRV and DASS measures along with the weak and inconclusive evidence metrics are all shown along with their region of practical equivalence (ROPE) diagrams in Fig 3. Mean heart rate showed evidence for practical equivalence between conditions (mode = 0.064, 95% CI [-0.028, 0.148], BF = 0.579, BF_ROPE = 7.17), as did the total cardiac variability SDNN (mode = 0.003, 95% CI [-0.161, 0.158], BF = 0.428, BF_ROPE = 5.37). In addition, the parasympathetic activity index (PAI) also showed practical equivalence (mode = -0.043, 95% CI [-0.172, 0.119], BF = 0.388, BF_ROPE= 6.61), alongwith two of the RespHRV meaures - RSA peak-valley amplitude (mode = 0.031, 95% CI [-0.111, 0.198], BF = 0.429, BF_ROPE = 4.84), and respiration-phase HF power (mode = 0.043, 95% CI [-0.122, 0.207], BF = 0.495, BF_ROPE = 3.52). Respiration-cardiac PLV also did not support a reliable post-intervention condition difference (mode = -0.091, 95% CI [-0.258, 0.067], BF = 0.769).

In the direct post-to-late-recovery contrast, LF/HF ratio showed evidence for a relative rebound, decreasing more after deep than control breathing from immediate post-rest to late recovery, although this effect was not retained after Bayesian FDR correction (mode = −0.185, 95% CI [−0.319, −0.048], BF = 9.24).

The DASS models showed the same overall pattern. No baseline-adjusted DASS condition effect survived Bayesian FDR correction. However, stress scores showed evidence against a robust condition difference (mode = -0.046, 95% CI [-0.118, 0.041], BF = 0.138, BF_ROPE = 70.80). Depression and anxiety scores showed strong evidence for practical equivalence (depression: mode = 0.000, 95% CI [-0.021, 0.018], BF = 0.015, BF_ROPE = 4.01 × 10^6; anxiety: mode = 0.006, 95% CI [-0.056, 0.058], BF = 0.056, BF_ROPE = 2044.68). Thus, although deep breathing produced clear within-condition changes, the baseline-adjusted post-intervention comparison indicated that sustained HRV and self-report profiles were largely comparable across the two paced-breathing frequencies.

### Deep coherent breathing selectively affected spectral, time-domain, and respiration-linked HRV during active practice

Finally, we tested frequency-specific physiological modulation during the breathing task itself. Intervention-period HRV was modelled as a function of pre-rest HRV and breathing condition (Model 1i). This model tested whether HRV during paced breathing differed between the deep and control breathing frequencies after accounting for pre-intervention levels.

Breathing frequency strongly modulated several HRV measures during the intervention. Deep breathing produced higher LF/HF ratio than control breathing during the intervention (mode = 0.926, 95% CI [0.723, 1.134], BF = 2.44 × 10^9), higher LF power (mode = 0.877, 95% CI [0.685, 1.067], BF = 5.28 × 10^7), and higher SDNN (mode = 0.620, 95% CI [0.443, 0.764], BF = 4.87 × 10^6). Respiration-phase HF power was also higher during deep than control breathing (mode = 0.551, 95% CI [0.386, 0.738], BF = 2.29 × 10^5). These were the strongest frequency-sensitive HRV measures during the breathing task. HRV metrics with very strong evidence, inconclusive evidence and those with practical equivalence are all shown along with their region of practical equivalence (ROPE) diagrams in Fig 4.

**Figure 4.**
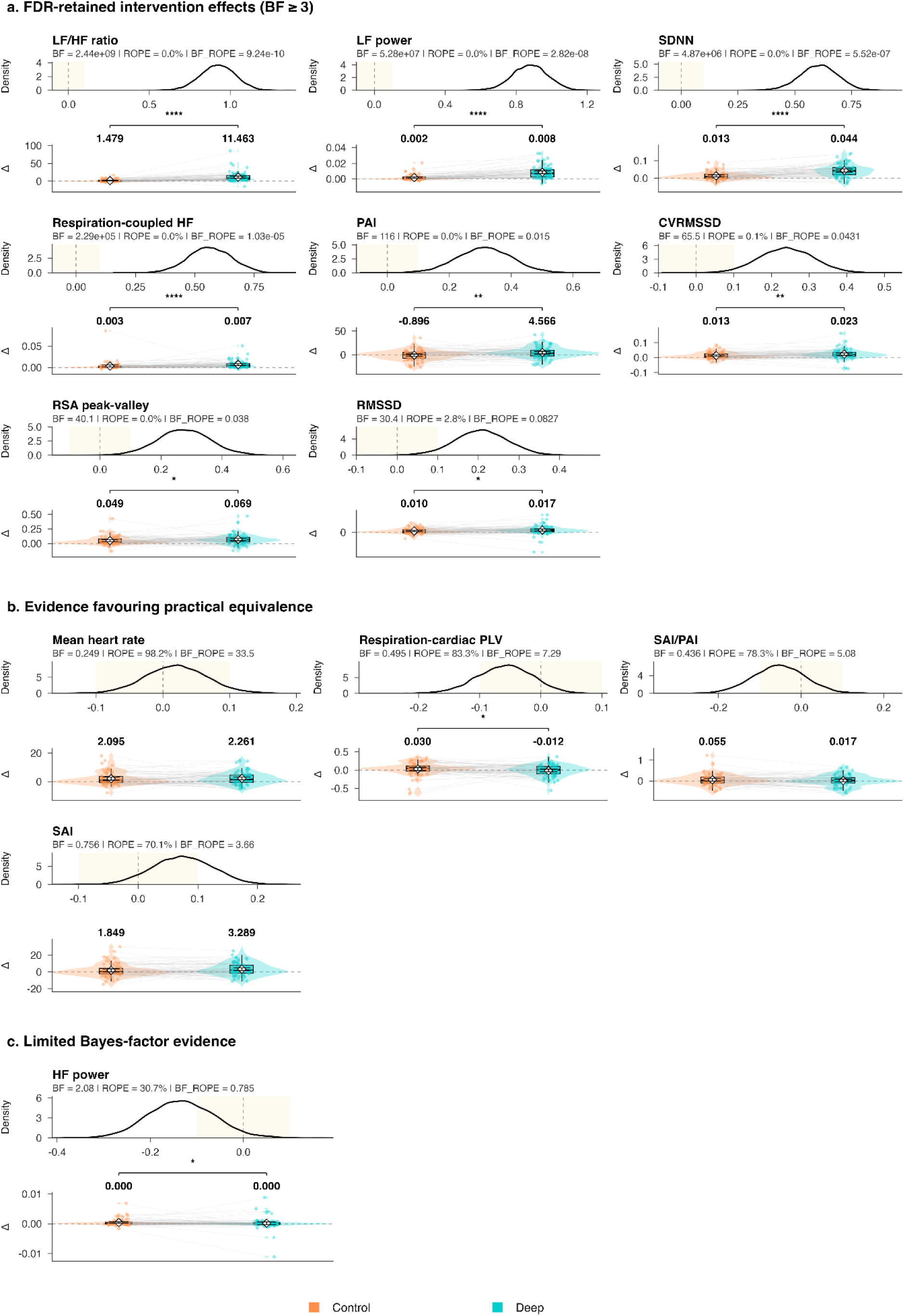
Baseline-adjusted intervention-period condition effects on HRV during deep coherent and active control breathing. **(a)** Eight HRV outcomes showed positive condition effects (deep minus control), meeting both Bayesian FDR correction and the Bayes-factor criterion (BF ≥ 3). **(b)** Mean heart rate, respiration-cardiac PLV, SAI/PAI ratio, and SAI showed evidence favouring practical equivalence (BF_ROPE > 3). **(c)** HF power survived Bayesian FDR correction but showed limited Bayes-factor evidence for a condition difference (BF = 2.08). For each outcome, the upper subpanel shows the posterior distribution of the baseline-adjusted condition effect, with the shaded region indicating the predefined ROPE (±0.10 standardized units) and the dashed vertical line indicating zero effect. Values above each posterior distribution indicate BF, the posterior percentage inside the ROPE, and BF_ROPE. The lower subpanel shows paired observed changes from pre-intervention rest to the intervention period (Δ) for control (orange) and deep coherent breathing (cyan). Individual observations are connected by participant; boxplots indicate the median and interquartile range, white diamonds and numerical labels indicate arithmetic means, and error bars indicate 95% confidence intervals of the means. Asterisks denote unadjusted paired Wilcoxon signed-rank test results (one, two, three, and four asterisks indicate p < .05, .01, .001, and .0001, respectively). These change-score comparisons are distinct from the baseline-adjusted Bayesian condition effects. **Abbreviations:** HRV, heart rate variability; ROPE, region of practical equivalence; BF, Bayes factor against the point-null hypothesis; BF_ROPE, Bayes factor favouring an effect inside vs outside the ROPE; FDR, false discovery rate; LF, low frequency; HF, high frequency; LF/HF, low-frequency/high-frequency power ratio; SDNN, standard deviation of normal-to-normal intervals; RMSSD, root mean square of successive differences; CVRMSSD, corrected RMSSD; RSA, respiratory sinus arrhythmia; PLV, phase-locking value; PAI, parasympathetic activity index; SAI, sympathovagal activation index; Δ, intervention minus pre-intervention value.

Additional frequency-sensitive intervention effects were observed for PAI, CVRMSSD, RMSSD and RSA peak-valley amplitude. PAI was higher during deep than control breathing (mode = 0.315, 95% CI [0.154, 0.503], BF = 116.35), as were CVRMSSD (mode = 0.239, 95% CI [0.098, 0.377], BF = 65.47), RMSSD (mode = 0.210, 95% CI [0.077, 0.334], BF = 30.42) and RSA peak-valley (mode = 0.265, 95% CI [0.107, 0.454], BF = 40.14). These effects indicate that the intervention period resolved frequency-dependent changes across both spectral and time-domain HRV measures.

By contrast, mean cardiac rate measures did not show frequency-specific intervention effects. Mean heart rate favoured practical equivalence between breathing frequencies during the intervention (mean heart rate: mode = 0.021, 95% CI [-0.071, 0.109], BF = 0.249, BF_ROPE = 33.36). Thus, breathing frequency was expressed most clearly in variability- and power-based HRV measures, especially LF power, LF/HF ratio, SDNN, respiration-phase HF power, PAI, CVRMSSD, RMSSD, and RSA peak-valley amplitude, rather than in mean cardiac rate.

### Breathing-rate-adjusted models showed whether selected HRV effects were explained by respiratory rate alone

We additionally examined HRV change models adjusted for breathing-rate change to test whether the observed HRV effects could be explained solely by respiratory-rate change. These analyses were interpreted cautiously because frequency-domain HRV indices are inherently sensitive to respiratory frequency: deep breathing near 0.1 Hz falls within the conventional LF band, whereas faster breathing can shift respiratory-linked variability toward the HF band.

In the direct post-rest HRV∼BR contrast, deep breathing did not show Bayesian FDR-retained differences from control breathing after accounting for breathing-rate change. Thus, although selected HRV changes remained evident after breathing-rate adjustment within each condition, the adjusted immediate post-rest HRV profile was not uniquely deep-specific. This supports the broader interpretation that post-intervention recovery was partly shared across paced-breathing conditions.

Condition-specific post-rest HRV∼BR models showed that selected effects remained evident after accounting for breathing-rate change. In the deep-breathing condition, SDNN remained increased after adjustment (mode = 0.266, 95% CI [0.125, 0.398], BF = 48.21), respiration-cardiac PLV remained decreased (mode = -0.429, 95% CI [-0.684, -0.190], BF = 10.84), and LF/HF ratio remained increased (mode = 0.152, 95% CI [0.062, 0.232], BF = 5.65). In the control condition, SDNN also remained increased after adjustment (mode = 0.364, 95% CI [0.231, 0.529], BF = 6310.13). Respiration-cardiac PLV also shifted in the control condition (mode = -0.349, 95% CI [-0.592, -0.066]), but this effect was ROPE-undecided and showed weak Bayes-factor evidence against the point null, so it was not emphasized as a strong adjusted control effect. These findings indicate that immediate post-rest HRV changes were not fully explained by respiratory-rate change alone, although they should not be interpreted as respiration-independent or uniquely deep-specific.

The intervention-based HRV∼BR models showed broad adjusted within-condition effects during both breathing conditions, indicating that paced breathing produced substantial cardiorespiratory changes beyond respiratory-rate change alone. In the deep-breathing condition, the strongest adjusted effects were observed for LF power (mode = 3.530, 95% CI [2.645, 4.399], BF = 1.97 × 10^6), respiration-phase HF power (mode = 3.615, 95% CI [2.407, 4.564], BF = 6.08 × 10^5), LF/HF ratio (mode = 1.793, 95% CI [1.297, 2.375], BF = 7.78 × 10^7), SDNN (mode = 1.129, 95% CI [0.881, 1.446], BF = 1.13 × 10^6), and RSA peak-valley amplitude (mode = 1.162, 95% CI [0.777, 1.480], BF = 2.43 × 10^4). Adjusted within-condition intervention effects were also observed in the control condition across several HRV indices, confirming that paced respiratory control itself produced substantial physiological modulation.

Critically, the direct intervention-period HRV∼BR contrast identified Bayesian FDR-retained deep-vs-control differences after adjustment for breathing-rate change. Deep breathing produced greater adjusted LF power than control breathing (mode = 0.440, 95% CI [0.113, 0.803], BF = 27.04), greater LF/HF ratio (mode = 0.465, 95% CI [0.195, 0.753], BF = 113.22), and greater SDNN (mode = 0.249, 95% CI [0.022, 0.481], BF = 5.47). LF power and LF/HF ratio were classified outside the ROPE, whereas SDNN remained ROPE-undecided. These adjusted contrasts indicate that the intervention-period deep-breathing signature was not reducible to respiratory-rate change alone, particularly for spectral redistribution and overall cardiac variability.

Additional sustained/recovery HRV∼BR models showed a more selective profile. In the deep condition, SDNN remained increased after breathing-rate adjustment (mode = 0.312, 95% CI [0.150, 0.439], BF = 18.54), and this effect survived Bayesian FDR correction. In the control condition, mean heart rate decreased (mode = -0.161, 95% CI [-0.229, -0.092], BF = 71.01), and SDNN showed an additional FDR-retained but ROPE-undecided adjusted effect (mode = 0.170, 95% CI [0.064, 0.301], BF = 1.91). Overall, these models sharpen the temporal interpretation: breathing-rate-adjusted deep-specific effects were clearest during active breathing, whereas post-rest HRV recovery remained more overlapping across paced-breathing conditions. The effects should therefore be interpreted as respiration-linked cardiorespiratory dynamics rather than as respiration-independent autonomic changes.

### Control & sensitivity analysis supported that the main observed effect are robust

Supplementary control analyses tested whether the post-intervention findings depended on baseline breathing rate, baseline heart rate, intervention-period HRV, condition order, age, sex, or BMI (Supplementary Analyses 1-5). Baseline breathing rate and participant characteristics did not systematically moderate the deep-vs-control effects, while baseline heart rate explained variation in several HRV outcomes without altering the condition contrast. Intervention-period HRV strongly predicted subsequent post-rest HRV, supporting continuity between physiology expressed during the breathing task and the immediate recovery period. Order-related findings were limited to exploratory, outcome-specific interactions and did not alter the overall interpretation.

Prior-sensitivity analyses supported the principal conclusions (Supplementary Analysis 6). The absence of robust baseline-adjusted and direct change-score differences between conditions was stable across prior specifications, while the clearest within-condition findings were the deep-breathing increases in SDNN and reduction in stress. Intervention-period effects were the most prior-robust, particularly for LF power, LF/HF, SDNN, respiration-phase HF power, PAI, RSA peak-valley amplitude, and CVRMSSD. Late-recovery effects were more selective and less uniformly prior-insensitive. Full estimates, Bayes factors, ROPE decisions and Bayesian FDR results are reported in Supplementary Analyses 1-6 & Supplementary Data 1.

## Discussion

We tested whether the cardiorespiratory physiology and affective state responses to deep coherent breathing are specific to its slow frequency and whether they persisted after practice. The central finding is that active control breathing produced post-intervention physiological changes comparable to deep coherent breathing. Namely, both deep and active control breathing conditions produced an immediate post-intervention increase in total cardiac variability and decrease in perceived stress. However, the strongest frequency-specific HRV changes were detectable during the breathing intervention itself. The findings support a distinction between active respiratory-driven HRV modulation during paced breathing, selective post-practice physiological and affective recovery, and broader regulatory effects of paced breathing.

### Deep coherent breathing produced an acute physiological and affective regulatory response sustained post intervention

A single session of deep coherent breathing was sufficient to alter post-rest cardiorespiratory physiology and perceived stress. SDNN increased, LF/HF ratio increased, respiration-cardiac PLV decreased, and stress scores decreased after deep breathing. The finding is consistent with the broader literature linking slow-paced breathing and breath-control practices to cardiovascular regulation and affective improvement (Laborde et al., 2017; Zaccaro et al., 2018; Fincham et al., 2023, Shao et al., 2024).

The HRV effects should be interpreted as changes in cardiorespiratory organization rather than as simple shifts in autonomic balance. LF power and LF/HF ratio are frequently reported in breathing and autonomic studies, but they are not direct indices of sympathetic activation (Menuet et al., 2025, de Geus et al., 2018). In this context, the LF/HF increase after deep breathing is best interpreted as an altered autonomic-respiratory state, not simply as a direct increase in sympathetic drive. Heartbeat dynamics reflect interacting sympathetic, parasympathetic, respiratory, vascular, and baroreflex mechanisms, rather than one-to-one mappings from frequency bands to autonomic branches (Valenza et al., 2018). Slower respiratory rhythms can amplify heart-period oscillations through these very mechanisms thereby increasing variability and power in lower-frequency ranges (Lehrer et al., 2003; Bilo et al., 2012). The accompanying increase in SDNN shows that the post-intervention effect was also evident in overall heart-period variability, although - by construction - SDNN can itself be increased by large slow oscillations. Together, these findings are best interpreted as respiratory-driven reorganization of cardiac dynamics, not as a simple shift in autonomic balance or a nonspecific relaxation effect.

Respiration-cardiac PLV findings complement this interpretation. Deep coherent breathing did not increase phase consistency during the intervention, despite pronounced increases in variability- and power-based HRV measures. However, during immediate post-rest, PLV decreased. Thus, larger cardiac oscillations were not accompanied by tighter respiration-cardiac phase alignment, supporting a distinction between oscillation magnitude and phase coupling (Bartsch et al., 2012; Lehrer et al., 2020). Cardiorespiratory coupling is shown to change in nonlinear and state-dependent ways, rather than simply increasing or decreasing along a single physiological dimension (Bartsch et al., 2012). It is also consistent with evidence indicating that large respiratory-cardiac oscillations can occur without stable phase alignment across the full recording period (Lehrer et al., 2020). This also supports the need to separate amplitude-based respiratory HRV measures from phase-coupling measures such as PLV and comprehensively report them in HRV studies.

### Active control breathing reveals shows similar post-intervention effects

The active control condition is central to interpreting the post-intervention findings. Breathing at each participant’s resting rate produced a robust increase in SDNN, showing that structured respiratory pacing alone was sufficient to increase overall heart-period variability during immediate recovery. As the comparator was another paced-breathing intervention rather than rest or inactivity, the SDNN increase cannot be attributed uniquely to breathing at six breaths per minute. Therefore, paced respiratory regulation can engage cardiovascular dynamics even when breathing is not slowed to the canonical deep coherent frequency.

The baseline-adjusted post-intervention models did not identify robust differences between deep coherent and active-control breathing across HRV or DASS outcomes, and several measures supported practical equivalence. As both conditions required sustained attention to breathing and regulation of respiratory timing, part of the immediate post-task response may reflect processes shared across paced-breathing practices rather than effects unique to breathing at six cycles per minute. The results indicate that, for mean HR and HRV measures such as SDNN, CVRMSSD, PAI, RSA and HF power centered Respiratory frequency - any remaining deep-vs-control difference was likely too small to be physiologically meaningful within the prespecified ROPE.

Both conditions involved deliberate respiratory pacing rather than one condition serving as passive rest. Structured breathing at an individually estimated resting rate may therefore engage some of the same short-term regulatory processes as deep coherent breathing, including respiratory regularity and sustained attention to breathing. Such shared features may help explain why both conditions converged on similar post-rest levels of overall cardiac variability, parasympathetic-leaning modulation, respiration-linked HRV, and affective state. This interpretation is consistent with evidence that different structured breathwork protocols can similarly influence short-term stress and autonomic regulation, even when they do not impose the same respiratory frequency (Laborde et al., 2017; Zaccaro et al., 2018; Fincham et al., 2023; Shao et al., 2024).

Practical equivalence does not imply that the two interventions produced identical physiological trajectories or mechanisms. When considering within-condition effects, deep coherent breathing showed clearer within-condition changes across SDNN, LF/HF, respiration-cardiac PLV, and perceived stress. Active-control condition separately showed only a robust change in SDNN. Increased overall heart-period variability therefore appears to be a shared consequence of paced respiratory regulation, whereas the additional spectral, coupling, and affective changes were observed more clearly after DB. The equivalence findings show that these different response patterns often converged on similar post-intervention endpoints after baseline adjustment and were not meaningfully different. Accordingly, the data do not support a broad sustained advantage of deep coherent breathing across HRV and DASS outcomes, while leaving selected measures such as LF/HF ratio and SAI unresolved rather than equivalent and therefore should not be incorporated into the equivalence interpretation.

This distinction is particularly important for stress. DB produced a robust reduction in perceived stress, whereas control breathing showed weaker but directionally similar evidence for stress reduction. This pattern is consistent with Fincham et al.’s large online breathwork study, which showed that breathwork reduced self-reported stress and that stress effects were not confined to deep coherent breathing alone (Fincham et al., 2023). When both conditions involve paced respiratory regulation, affective improvement may not be uniquely attributable to slow frequency alone.

### Deep coherent breathing reorganized HRV through active respiratory-cardiac modulation

Expectedly, the strongest evidence for frequency specificity appeared during the intervention itself. Deep breathing produced higher LF power, LF/HF ratio, SDNN, respiration-phase HF power, PAI, RSA peak-valley amplitude, RMSSD, and CVRMSSD than control breathing after adjustment for pre-rest levels. This pattern demonstrates that paced breathing frequency is strongly expressed in HRV measures that capture variability magnitude, spectral redistribution, and respiration-linked heart-period dynamics.

The experimental manipulation also corresponds to one component of Yogic Prāṇāyāma: deliberate regulation of respiratory timing. The strongest deep-breathing effects emerged while participants were actively maintaining the trained rhythm, supporting the idea that DB acts through active respiratory-cardiac regulation rather than passive relaxation alone. During paced breathing, respiratory timing can shape venous return, vagal efferent modulation, baroreflex engagement, respiratory sinus arrhythmia, and heart-period oscillatory structure. Consistent with recent calls to treat respiration-linked cardiac variability as a specific respiratory-cardiac phenomenon rather than a generic proxy for vagal tone (Menuet et al., 2025), breathing frequency was expressed most clearly in respiration-phase HF power, RSA peak-valley amplitude, and time-domain variability, whereas mean heart rate was practically comparable between conditions.

The less expected and intriguing finding is the differential sensitivity of HRV indices to breathing frequencies. Ali et al. (2023) showed that slow deep breathing can markedly increase RSA and SDNN without a corresponding increase in RMSSD. Because RMSSD may underrepresent large, slow respiratory-driven oscillations, it should not be interpreted in isolation as a measure of parasympathetic reactivity during breathing near 0.1 Hz. We therefore interpret the RMSSD and CVRMSSD effects alongside RSA peak-valley amplitude, respiration-phase power, SDNN, and spectral measures, rather than as standalone evidence of increased vagal tone. The asymmetry indices further refined this interpretation: deep breathing increased PAI, suggesting stronger deceleration-linked cardiac modulation, but SAI and SAI/PAI remained practically equivalent to control. Thus, DB selectively amplified respiratory-linked, parasympathetic-leaning cardiac deceleratory dynamics without producing a broad shift in cardiac acceleration - deceleration balance, heart-rate or phase-locking.

### Breathing-rate adjustment sharpened the respiratory mechanism

We observed a slight general slowing of breathing frequency post-intervention and the breathing-rate-adjusted analyses provided an important mechanistic refinement. The adjusted models showed that the respiratory-frequency explanation is not sufficient. In the immediate post-rest models, the direct deep-vs-control HRV contrast did not survive Bayesian FDR correction after accounting for breathing-rate change, indicating that adjusted post-intervention recovery was not uniquely deep-specific. This is an important boundary condition: once respiratory-rate change is included, post-rest HRV recovery appears partly shared across paced-breathing conditions. However, selected within-condition effects remained evident after adjustment, including SDNN, LF/HF ratio, and respiration-cardiac PLV after deep breathing, and SDNN after control breathing. Thus, immediate recovery effects were not fully explained by respiratory-rate change alone, but neither should they be interpreted as respiration-independent or exclusively slow-frequency-specific.

The strongest breathing-rate adjusted evidence for DB specificity emerged during the intervention itself. Even after accounting for breathing-rate change, deep breathing continued to differ from control breathing in LF power, LF/HF ratio, and SDNN. This pattern is physiologically informative. LF power and LF/HF reflect the expected redistribution of respiratory-linked cardiac oscillations toward the LF range during DB, but the accompanying SDNN effect indicates that the signal was not merely a relabelling of spectral power. It also involved greater total heart-period variability. Together, these findings suggest that DB amplified the strength and temporal organization of cardiac oscillations during active practice, rather than simply changing the number of breaths per minute.

These models should not be interpreted as removing respiration from HRV, because respiratory physiology is not reducible to breaths per minute. Breathing frequency is only one component of the respiratory drive: respiratory depth, inspiratory-expiratory timing, regularity, phase lag between respiration and heart period, baroreflex engagement, and recovery dynamics can all shape HRV. This distinction is especially important for frequency-domain indices. Deep breathing near 0.1 Hz falls within the conventional LF band, so increases in LF power and LF/HF ratio during slow-paced breathing are partly expected consequences of where the respiratory rhythm enters the HRV spectrum. For this reason, LF/HF was not interpreted as a direct index of sympathovagal balance, but as a marker of frequency-dependent reorganization of cardiovascular oscillatory dynamics (Cheng-Deng Kuo and Gau-Yang Chen, 1998; Grossman & Taylor, 2007; Billman, 2013; Shaffer et al., 2017).

### Implications for HRV measurement and breathing-intervention designs

A major implication of these findings is that HRV outcomes must be interpreted in relation to the respiratory context in which they are measured. Time-domain, spectral, and respiration-linked HRV measures did not behave interchangeably. LF power, LF/HF ratio, SDNN, respiration-phase HF power, PAI, RSA peak-valley amplitude, RMSSD, and CVRMSSD were sensitive to breathing frequency during the intervention, whereas mean heart rate and respiration-cardiac PLV were not robust frequency-specific markers during paced breathing. This pattern supports multi-index HRV assessment rather than reliance on a single summary metric.

The findings also emphasize the importance of separating intervention-period physiology from post-intervention recovery. Studies that measure HRV only after a breathing intervention may miss the strongest frequency-dependent dynamics. Conversely, studies that measure only during the intervention may overestimate the degree to which frequency-specific modulation persists into rest. In line with methodological recommendations for pre-post designs, the present analyses used baseline-adjusted models for the main condition comparisons and change-score models to characterize within-condition change (Van Breukelen, 2006; Jennings & Cribbie, 2016). This distinction changed the inferential picture: intervention-period models showed strong frequency specificity, whereas sustained post-intervention models showed a broader deep-breathing recovery profile but limited direct deep-vs-control separation after accounting for baseline levels.

The data indicate that deep coherent breathing produces pronounced cardiorespiratory modulation while the technique is being performed. Whether these acute physiological effects translate into superior therapeutic outcomes requires repeated-session and clinical studies. If the goal is immediate post-practice stress reduction, the difference between DB and control paced breathing may be smaller after a single session than during the intervention itself: deep breathing robustly reduced stress scores (BF = 79.32), while control breathing showed (BF = 2.77) for stress score reduction. This clarifies that DB produced the strongest task-period physiological signature and the broader immediate recovery profile, while paced breathing more generally engaged measurable post-practice physiological regulation. Future studies should test whether repeated sessions, individualized resonance-frequency breathing, or longer training protocols strengthen the specificity and durability of these effects.

### Strengths, limitations and future directions

Several features strengthen the present study. The design directly compared two controlled breathing frequencies compared to the previous studies that tested against an inactive rest condition. This allowed us to distinguish effects of breathing frequency from effects of paced respiratory control more generally. The protocol separated intervention-period physiology, immediate recovery, and later recovery, allowing us to show that frequency-specific HRV modulation was strongest during paced breathing, whereas post-intervention recovery showed a stronger deep-breathing within-condition profile but limited direct condition separation. The analyses combined baseline-adjusted post-intervention models, within-condition change-score models, intervention-phase models, ROPE-based evidence for practical equivalence, Bayesian FDR correction, and prior-sensitivity analyses. This approach allowed evidence for both presence and absence of meaningful effects to be evaluated explicitly. The control and sensitivity analyses further strengthen this interpretation by showing that the main pattern was not explained by baseline breathing rate, baseline heart rate, condition order, testing day, age, sex, BMI, or prior choice.

Limitations should also be acknowledged. First, the study tested immediate effects of a single breathing session. Sustained effects may differ after repeated practice, longer interventions, or other training protocols such as HRV biofeedback. Second, the deep breathing condition used a fixed rate of six breaths per minute rather than individually titrated resonance frequency. Although this rate approximates the cardiovascular resonance range for many individuals, it may not coincide with each participant’s optimal resonance frequency. Future work should test whether individualized resonance-frequency breathing strengthens or prolongs the effects observed here. Third, LF/HF ratio remains physiologically debated and should not be interpreted as a pure sympathovagal balance index. We therefore interpret LF/HF changes as reflecting frequency-dependent reorganization of cardiovascular oscillatory dynamics, not as direct evidence for increased sympathetic activity which can be further tested with electro-oculography.

Finally, the PLV findings should be interpreted as phase-coupling effects rather than as respiratory-HRV amplitude effects. The analyses support a sustained decrease in respiration-cardiac PLV after deep breathing, but PLV was not a primary intervention-period frequency marker. This pattern is not contradictory, because PLV captures consistency of respiratory-cardiac phase alignment, whereas SDNN, LF/HF ratio, RSA peak-valley amplitude, and respiration-phase HF power capture other aspects of variability magnitude, spectral organization, and respiration-linked cardiac modulation. However, the present study cannot determine whether the post-intervention PLV decrease reflects respiratory regularity, variability in phase lag, respiratory depth, altered lag structure between respiration and heart period, or another feature of cardiorespiratory recovery. Future analyses that model phase lag, respiratory depth, and time-resolved coupling may clarify this dissociation.

The present analyses confirm when breathing frequency most strongly modulates physiology: during paced breathing rather than as a simple uniform post-practice effect. Future EEG analyses of the simultaneously acquired EEG recordings might identify intervention-related changes in neural markers, including cortical oscillatory activity, aperiodic activity, and brain-body coupling. These analyses could also assess whether such neural dynamics are associated with autonomic signatures or explain individual differences in perceived stress reduction and recovery following breathing practice.

## Conclusion

Deep coherent breathing produced a clear acute regulatory response, increasing SDNN and LF/HF ratio, reducing respiration-cardiac PLV, and lowering perceived stress after the intervention. The active control condition, in which breathing was paced at each participant’s resting respiratory rate, showed that respiratory pacing alone, even without a low-frequency breathing component, produced a robust post-intervention increase in SDNN. The most decisive evidence for DB specificity emerged during the breathing intervention itself: deep breathing robustly reorganized spectral, time-domain, and respiration-linked HRV indices relative to control breathing, while sustained post-intervention contrasts showed limited direct condition separation after accounting for baseline levels. These findings resolve a central ambiguity in breathwork research. DB is not merely a generic relaxation exercise, but neither are all post-practice benefits uniquely attributable to slow frequency. Instead, breathing frequency most powerfully shapes cardiorespiratory dynamics during active practice, whereas post-practice recovery seems to reflect a mixture of DB-specific physiological carryover and broader regulatory effects of paced respiratory control. Active-comparator designs are therefore essential for separating frequency-specific mechanisms from the shared effects of structured breath regulation.

## Data availability statement

The pseudonymised analysis-ready data underlying this study are publicly available through the OSF at **<u>10.17605/osf.io/t4uaw</u>**. Direct identifiers, exact experimental dates, original study identifiers, and the private identifier mapping are not included. The present release contains the analysis-ready derived data. The source EEG, ECG, and respiration recordings are planned for release in a subsequent data publication.

## Code availability statement

The preprocessing, statistical-analysis, validation, and figure-generation code is publicly available at https://github.com/AbhayKoushik/DeerghaPraaNa-TheBreathingHeart. The repository contains the documented computational environments and an automated, checksum-verified workflow for downloading and validating the registered OSF dataset.

## Preregistration

The study hypotheses and analysis plan were preregistered at https://osf.io/9bkca/. Any deviations from the preregistered analysis plan are described in the Supplementary Information

## Supporting information

Supplemental Data and Analysis

## Acknowledgements

This project is supported by the Max Planck Society.

## Author contributions

Abhay Koushik - Conceptualization, Methodology, Software, Validation, Formal analysis, Investigation, Data curation, Visualization, Project administration, Writing - original draft, Writing - review & editing.

Maria Azanova - Conceptualization, Methodology, Investigation, Writing - review & editing. Vadim Nikulin - Conceptualization, Supervision, Writing - review & editing.

Arno Villringer - Conceptualization, Resources, Funding acquisition, Supervision, Writing - review & editing.

## Competing interests

The authors declare no competing interests.

## Notes

https://osf.io/t4uaw

https://osf.io/73mz4/files/osfstorage

### Competing Interest Statement

The authors have declared no competing interest.

