## Supplemental Data and Analysis for "Deep coherent breathing selectively reorganizes cardiorespiratory dynamics during practice and reveals shared recovery with paced-breathing control"

Corresponding author: Abhay Koushik (abhaykoushik01@gmail.com), Arno Villringer (villringer@cbs.mpg.de)


### Control and sensitivity analysis framework

Supplementary control analyses used the same preprocessing, outcome transformations, multilevel structure, and primary prior specifications as the corresponding main analyses. Prior sensitivity was assessed using narrow and wide priors for HRV models and medium and base priors for DASS models. Evidence was summarized using the posterior mode, 95% credible interval, Bayes factor against the point-null, posterior mass within the region of practical equivalence (ROPE; ±0.10 standardized units), Bayes factor for practical equivalence, and Bayesian false-discovery-rate correction at $q=.05$. Complete parameter-level results are provided in Supplementary Data 1. The primary prior was medium for HRV outcomes and wide for DASS outcomes.

#### Supplementary Data 1. Complete Bayesian ROPE/FDR model summary

Supplementary Data 1 provides the complete Bayesian model-summary table for all reported main, breathing-rate-adjusted, control, and sensitivity analyses. For each model, the table reports the model code, analysis family, prior specification, outcome variable, tested parameter, maximum-a-posteriori estimate of the posterior mode, 95% credible interval, Bayes factor against and in favour of the point-null hypothesis, posterior percentage inside the ROPE, Bayes factor for practical equivalence (BF_ROPE), Bayesian FDR-adjusted discovery status, ROPE decision, and available convergence diagnostics. This table provides a transparent audit trail for all retained, inconclusive, practically equivalent, and sensitivity-dependent findings reported in the manuscript and Supplementary Information.

Supplementary Data 1. Complete Bayesian ROPE/FDR model summary. Rows correspond to tested model parameters across the main HRV and DASS analyses, breathing-rate-adjusted models, supplementary control analyses, and prior-sensitivity analyses. Mode indicates the maximum-a-posteriori estimate of the posterior mode; CI_low and CI_high indicate the lower and upper bounds of the 95% credible interval; bf_against_null and bf_for_null is the Bayes factor against and for the point-null respectively; ROPE_Percentage is the posterior percentage inside the region of practical equivalenceand BF_ROPE is the Bayes factor favouring the effect lying inside the ROPE. An ‘NA’ in BF_ROPE indicates that a finite reciprocal BF_ROPE could not be calculated because the corresponding evidence estimate favouring values outside the ROPE was numerically zero. rope_decision reports the ROPE-based classification. bayes_fdr_q is the prespecified Bayesian FDR target level, and ‘discover’ indicates whether the effect was retained after Bayesian FDR correction. . Model-code definitions are provided in the model key.

A separate model-code key is provided as “Supplementary_Data_1_model_code_key.csv” alongside “Supplementary_Data_1_complete_Bayesian_ROPE_FDR_model_summary.csv” to define the abbreviated model labels used in the complete results table.

Supplementary Data 1 and model_code_key.csv available in the OSF project here: https://osf.io/73mz4/files/osfstorage. Following sections detail the supplementary analyses 1-6.

#### Supplementary Table 1. Participant characteristics and analysis-specific inclusion.

Participant characteristics are shown for the completed-session sample and for the analysis-specific HRV and DASS samples. Values are reported as sample size, sex distribution, age, BMI, and intervention order. Sex is shown as female/male; age and BMI are reported as mean ± SD [range]; intervention order is shown as deep-first/control-first. Of 81 recruited participants, 79 completed both experimental sessions; 2 subjects did not complete participation. The HRV analysis sample included 71 participants after exclusion for ECG/respiration quality-control failure or incomplete HRV condition coverage. The DASS analysis sample included 76 participants after exclusion for missing or incomplete questionnaire data. HRV and DASS samples are reported separately because physiological and questionnaire data had modality-specific quality-control and completeness criteria.

**Supplementary Table 1. Participant characteristics and analysis-specific inclusion**

| Sample | N | Female / Male | Age, mean ± SD [range] | BMI, mean ± SD [range] | Deep-first / Control-first | Exclusion notes |
| --- | --- | --- | --- | --- | --- | --- |
| Completed both sessions | 79 | 41 / 38 | 26 ± 3.3 [19.5–35.5] | 23.8 ± 4 [17.2–41] | 38 / 41 | Completed both experimental sessions; subject numbers 50 and 55 were recruited but did not complete both sessions |
| DASS analysis sample | 76 | 40 / 36 | 26.1 ± 3.4 [19.5–35.5] | 23.8 ± 4.1 [17.2–41] | 37 / 39 | Excluded subject numbers: 3, 20, and 27 because of missing/incomplete questionnaire data |
| HRV analysis sample | 71 | 39 / 32 | 25.9 ± 3.4 [19.5–35.5] | 23.9 ± 4.2 [17.2–41] | 33 / 38 | Excluded subject numbers: 3, 4, 15, 46, 60, 66, 72, and 73 because of ECG/respiration quality-control failure or incomplete HRV condition coverage |

HRV and DASS samples are reported separately because physiological and questionnaire data were subject to modality-specific quality-control and completeness criteria.

#### Supplementary Analysis 1. Baseline breathing rate did not moderate post-intervention condition effects

To test whether baseline respiratory rate explained or moderated sustained post-intervention HRV effects, we fitted baseline-adjusted models including the interaction between condition and baseline breathing rate:

HRV(rs-post) ~ HRV(rs-pre) + Condition × BaselineBR + (1 | Participant)

These analyses tested whether participants’ resting breathing rate altered the estimated deep-vs-control effect after the intervention. No condition-by-baseline-breathing-rate interaction was retained after Bayesian FDR correction. No condition-by-baseline-breathing-rate interaction was retained after Bayesian FDR correction. The largest non-retained interaction was observed for mean heart rate (mode = 0.101, 95% CI [0.023, 0.195], BF = 3.19), and remained inconclusive as per the ROPE. Thus, baseline breathing rate did not provide evidence for systematic moderation of immediate post-intervention deep-vs-control HRV effects.

---

#### Supplementary Analysis 2. Baseline heart rate explained HRV level but not condition-specific effects

To test whether baseline cardiac state moderated the post-intervention condition effect, we fitted baseline-adjusted HRV models including the interaction between condition and baseline heart rate:

HRV(rs-post) ~ HRV(rs-pre) + Condition × BaselineHR + (1 | Participant)

Baseline heart rate was associated with several post-intervention HRV outcomes, indicating that resting cardiac state explained meaningful variance in subsequent HRV. Under the primary HRV prior, baseline heart-rate effects were retained for PAI (mode = -0.353, 95% CI [-0.558, -0.163], BF = 80.24), SAI/PAI (mode = 0.398, 95% CI [0.164, 0.612], BF = 79.33), and SAI (mode = 0.362, 95% CI [0.133, 0.559], BF = 60.25). Mean heart rate was also retained after Bayesian FDR correction, although the evidence was weaker and ROPE-undecided (mode = 0.263, 95% CI [-0.083, 0.631], BF = 1.96). In contrast, condition-by-baseline-heart-rate interactions were not retained as reliable discoveries; the largest non-retained interaction was for RMSSD (mode = 0.113, 95% CI [-0.002, 0.255], BF = 1.35). Thus, baseline heart rate influenced overall HRV levels but did not explain the absence of robust sustained deep-vs-control differences.

---

#### Supplementary Analysis 3. Intervention-period HRV predicted post-rest HRV

To assess whether physiological dynamics during the breathing task explained later recovery physiology, we modelled post-rest HRV as a function of pre-rest HRV, intervention-period HRV, and condition:

HRV(rs-post) ~ HRV(rs-pre) + HRV(intervention) + Condition + (1 | Participant)

Intervention-period HRV predicted post-rest HRV across multiple outcomes. The strongest retained predictor effects were observed for SAI (mode = 0.413, 95% CI [0.278, 0.547], BF = 94781.83), mean heart rate (mode = 0.343, 95% CI [0.206, 0.472], BF = 3813.94), respiration-cardiac PLV (mode = 0.284, 95% CI [0.175, 0.398], BF = 2657.71), SAI/PAI (mode = 0.347, 95% CI [0.219, 0.490], BF = 1496.17), PAI (mode = 0.273, 95% CI [0.131, 0.417], BF = 183.50), HF power (mode = 0.254, 95% CI [0.112, 0.377], BF = 84.10), and RMSSD (mode = 0.236, 95% CI [0.098, 0.398], BF = 38.54). Additional retained but more modest predictor effects were observed for CVRMSSD (mode = 0.223, 95% CI [0.076, 0.379], BF = 15.37), respiration-phase HF power (mode = 0.201, 95% CI [0.058, 0.362], BF = 7.61), RSA peak-valley amplitude (mode = 0.161, 95% CI [0.010, 0.288], BF = 2.54), and SDNN (mode = 0.166, 95% CI [0.017, 0.316], BF = 2.28). Once intervention-period HRV was included, no additional condition effect was retained. This indicates substantial continuity between cardiorespiratory dynamics during the breathing task and subsequent recovery physiology.

---

#### Supplementary Analysis 4. Condition order effects were limited and outcome-specific

To test whether session order influenced post-intervention effects, we fitted baseline-adjusted moderation models including the interaction between condition and order:

Outcome(post) ~ Outcome(pre) + Condition × Order + (1 | Participant)

For HRV outcomes, respiration-phase HF power showed an exploratory condition-by-order interaction under the primary HRV prior (mode = -0.350, 95% CI [-0.617, -0.026], BF = 5.76). This effect was retained after Bayesian FDR correction, but the ROPE decision was undecided and the effect should therefore be interpreted cautiously. For DASS outcomes, stress showed a moderate evidence for a condition-by-order interaction under the primary DASS prior (mode = -0.208, 95% CI [-0.392, -0.038], BF = 4.04), but this effect was not retained after Bayesian FDR correction. No corresponding order effects were retained for anxiety (mode = -0.031, 95% CI [-0.210, 0.143], BF = 0.17) or depression (mode = -0.003, 95% CI [-0.099, 0.052], BF = 0.07). Thus, order-related effects were limited, exploratory, and outcome-specific.

---

#### Supplementary Analysis 5. Age, sex, and BMI did not systematically moderate condition effects

To test whether participant characteristics moderated post-intervention condition effects, we fitted separate baseline-adjusted models including interactions between condition and age, sex, or BMI:

Outcome(post) ~ Outcome(pre) + Condition × Age + (1 | Participant)

Outcome(post) ~ Outcome(pre) + Condition × Sex + (1 | Participant)

Outcome(post) ~ Outcome(pre) + Condition × BMI + (1 | Participant)

No age-, sex-, or BMI-by-condition interaction was retained after Bayesian FDR correction for HRV or DASS outcomes. For HRV, the largest non-retained interactions were age × condition for SDNN (mode = -0.149, 95%

CI [-0.306, 0.029], BF = 1.27), sex × condition for HF power (mode = -0.199, 95% CI [-0.466, 0.083], BF = 1.16), and BMI × condition for LF/HF ratio (mode = 0.161, 95% CI [-0.003, 0.372], BF = 1.86). For DASS outcomes, interaction evidence was negligible across age, sex, and BMI models, with the largest BF observed for sex × condition on stress (mode = 0.056, 95% CI [-0.119, 0.241], BF = 0.21). Thus, participant characteristics did not provide evidence for systematic moderation of post-intervention deep-vs-control effects.

---

#### Supplementary Analysis 6. Prior sensitivity analyses supported the main conclusions

We assessed prior sensitivity for the main model families: baseline-adjusted post-intervention condition effects, direct deep-vs-control change-score contrasts, within-condition change-score models, and intervention-period frequency effects. HRV models were compared across alternative HRV priors, and DASS models were compared across alternative DASS priors.

The absence of robust baseline-adjusted post-intervention deep-vs-control effects was stable across sensitivity analyses. Under the primary HRV prior, the largest baseline-adjusted HRV candidate was LF/HF ratio (mode = 0.164, 95% CI [-0.012, 0.353], BF = 2.88), but this was not retained after Bayesian FDR correction. The corresponding DASS models showed no retained deep-vs-control effects for stress (mode = -0.046, 95% CI [-0.118, 0.041], BF = 0.14), anxiety (mode = 0.006, 95% CI [-0.056, 0.058], BF = 0.06), or depression (mode = 0.000, 95% CI [-0.021, 0.018], BF = 0.01).

The direct deep-vs-control change-score contrasts were also stable, with no Bayesian FDR-retained effects across HRV or DASS outcomes. Under the primary HRV prior, the strongest direct change-score candidate was respiration-cardiac PLV (mode = -0.163, 95% CI [-0.424, 0.153], BF = 0.84), which remained inconclusive. For DASS change-score contrasts, stress showed no retained direct deep-vs-control difference (mode = -0.051, 95% CI [-0.190, 0.066], BF = 0.19).

Within-condition change-score models showed selective recovery effects. After deep breathing, SDNN increased robustly (mode = 0.282, 95% CI [0.116, 0.401], BF = 155.35), LF/HF increased (mode = 0.148, 95% CI [0.074, 0.228], BF = 124.35), and respiration-cardiac PLV decreased (mode = -0.320, 95% CI [-0.551, -0.140], BF = 67.36). Deep breathing also reduced DASS stress (mode = -0.188, 95% CI [-0.287, -0.095], BF = 79.32). After control breathing, SDNN increased robustly (mode = 0.237, 95% CI [0.158, 0.419], BF = 825.46), whereas other control-condition changes were weaker or ROPE-undecided.

Across the HRV sensitivity analyses, the deep-breathing SDNN increase was the most stable immediate post-rest effect and was retained under the narrow, medium, and wide priors. The deep-breathing LF/HF increase and PLV decrease were retained under the primary and wider prior specifications but not under the narrow prior. After control breathing, the SDNN increase was retained under the primary and wider priors but not under the narrow prior. For DASS outcomes, the reduction in stress after deep breathing was retained across all evaluated DASS priors, whereas the corresponding control-condition stress effect was not stable across prior specifications.

Late-recovery effects were more selective. After deep breathing, SDNN and RSA peak-valley amplitudes were retained under the primary and wider HRV priors but not under the narrow prior. After control breathing, mean heart rate was retained under the primary and wider priors but not under the narrow prior. Direct deep-vs-control late-recovery contrasts produced no Bayesian FDR-retained discoveries across the evaluated priors.

The intervention-period frequency models were the most robust across sensitivity analyses. Under the primary HRV prior, deep breathing produced retained increases in LF/HF ratio (mode = 0.926, 95% CI [0.723, 1.134], BF = $2.44 \times 10^9$), LF power (mode = 0.877, 95% CI [0.685, 1.067], BF = $5.28 \times 10^7$), SDNN (mode = 0.620, 95% CI [0.443, 0.764], BF = $4.87 \times 10^6$), respiration-phase HF power (mode = 0.551, 95% CI [0.386, 0.738], BF = $2.29 \times 10^5$), PAI (mode = 0.315, 95% CI [0.154, 0.503], BF = 116.35), CVRMSSD (mode = 0.239, 95% CI [0.098, 0.377], BF = 65.47), RSA peak-valley amplitude (mode = 0.231, 95% CI [0.107, 0.454], BF = 40.14), and RMSSD (mode = 0.210, 95% CI [0.077, 0.334], BF = 30.42). These results support the main conclusion that DB selectively shaped spectral, time-domain, and respiration-linked HRV during active practice, while sustained post-intervention deep-vs-control differences were limited.

---

**Deviations from the preregistration.** The preregistered primary baseline-adjusted HRV and DASS models were retained. The region of practical equivalence was narrowed from ±0.20 to ±0.10 standardized units, providing a more conservative criterion for practical equivalence. Additional intervention-period, within-condition change, late-recovery, breathing-rate-adjusted, order, and demographic analyses were conducted to assess robustness and mechanism; these analyses were treated as secondary, control, or exploratory analyses and did not replace the preregistered primary comparisons. As an additional omnibus robustness analysis, HRV outcomes were modeled across pre-intervention rest, intervention, immediate post-intervention rest, and late recovery using Condition × Time mixed models. Condition-dependent change was concentrated during the intervention period, with eight of 13 intervention-period interaction terms retained after Bayesian FDR correction, whereas no Condition × Time interactions were retained at immediate post-intervention rest or late recovery. This pattern was consistent with the targeted analyses.
